# Host-Directed Antiviral and Immunomodulatory Mechanisms of a Novel Triazolo[1,5-*a*]pyrimidine Derivative Against Influenza A Virus

**DOI:** 10.64898/2026.12.14.773966

**Authors:** Yulia Skvortsova, Oksana Bychenko, Artem Grigorov, Ivan Korchagin, Lyudmila Borets, Marina Shevchenko, Dmitry Koroev, Elena Vodovozova, Vadim Makarov, Tatyana Azhikina

## Abstract

The rapid emergence of drug-resistant influenza A virus (IAV) strains limits the long-term efficacy of direct-acting antivirals, highlighting the urgent need for host-directed therapy. Here, we evaluated the *in vivo* antiviral efficacy and host-directed mechanisms of a novel triazolo[1,5-*a*]pyrimidine derivative (hereafter compound 187), which lacks direct antiviral activity *in vitro*.

Antiviral efficacy was assessed in a lethal BALB/c mouse pneumonia model induced by mouse-adapted influenza A/California/04/2009 (H1N1) virus. To capture the drug-induced host response without confounding viral transcriptional influence, transcriptomic (RNA-seq), RT-qPCR, Western blot, and HPLC analyses were performed in uninfected mice (whole lungs and bronchoalveolar lavage-depleted lung parenchyma) as well as in MDCK epithelial and RAW264.7 macrophage cell lines.

Oral administration of compound 187 at an optimal prophylactic-therapeutic regimen of 100 mg/kg/day (initiated 4 h prior to infection) significantly increased survival from 20% to 70%, attenuated body weight loss, and reduced pulmonary viral titers, matching the protective efficacy of oseltamivir. Transcriptome profiling revealed cell-type divergence: in whole lungs, compound 187 upregulated transcription of cytosolic nucleic acid-sensing and interferon-signaling components alongside the cholesterol efflux transporter *Abcg1*. Conversely, these activations were absent in lavaged lung parenchyma, which instead exhibited downregulation of pro-inflammatory neutrophil-recruiting chemokine *Cxcl2*, its regulators (*Cebpd*, *Chrm3*), and cellular stress mediators (*Ddit4*, *Cdkn1a*). Additionally, compound 187 downregulated histone deacetylase 2 (*Hdac2*) and post-transcriptionally reduced pulmonary viperin protein abundance.

Thus, compound 187 protects against lethal influenza through complex host-directed mechanism: priming antiviral readiness, while simultaneously suppressing pro-inflammatory chemokine signaling and stress in the lung parenchyma.

## Introduction

Acute respiratory viral infections remain a critical global healthcare and socioeconomic burden, accounting for up to 90% of all infectious diseases and representing a leading cause of morbidity, hospitalization, and long-term cardiopulmonary complications, particularly among young children, older adults, and immunocompromised individuals (Hanage and Schaffner, 2025; Leung, 2021). Major respiratory pathogens, including influenza viruses, parainfluenza viruses, respiratory syncytial virus, adenoviruses, and coronaviruses, frequently trigger severe lower respiratory tract infections and viral pneumonia (Bajema et al., 2025; Leung, 2021). Seasonal influenza alone affects approximately 1 billion people annually, resulting in 290,000 to 650,000 respiratory deaths worldwide (World Health Organization, 2022; (Hanage and Schaffner, 2025)). Furthermore, the vast diversity of respiratory pathogens (over 200 distinct species), combined with the high mutation rates of RNA viruses and the lack of proofreading activity in viral RNA polymerases, drives continuous antigenic drift, reassortment, and immune escape (Chakraborty et al., 2022; Yang et al., 2026). Consequently, vaccine-induced immunity is often short-lived or mismatched against circulating variants, necessitating frequent vaccine reformulation and limiting the overall efficacy of specific immunoprophylaxis (Chakraborty et al., 2022; Yang et al., 2026).

Currently approved antiviral therapeutics rely predominantly on direct-acting antivirals (DAAs) that target virus-encoded proteins, such as M2 ion channel blockers (amantadine), neuraminidase inhibitors (oseltamivir, zanamivir), and viral RNA-dependent RNA polymerase (RdRp) inhibitors (baloxavir marboxil, favipiravir) (Bonomini et al., 2025). However, the intense selective pressure exerted by DAAs on rapidly mutating viral genomes inevitably drives the emergence of drug-resistant strains, such as widespread adamantane resistance, neuraminidase inhibitor-resistant mutants, and baloxavir-resistant variants, thereby compromising clinical utility (Bonomini et al., 2025; Manzoor et al., 2017).

Host-directed therapy (HDT), or host-targeting antivirals (HTAs), has emerged as a transformative paradigm in antiviral drug discovery (Beran et al., 2025; Kaufmann et al., 2018; Zumla et al., 2016). Rather than inhibiting the pathogen directly, HDT modulates evolutionarily conserved host cellular factors and immune pathways essential for viral replication or disease pathogenesis, offering a significantly higher genetic barrier to viral escape and potential broad-spectrum activity (Beran et al., 2025; Yang et al., 2026). Contemporary host-directed therapy (HDT) strategies for respiratory infections, particularly influenza A virus (IAV), target several critical stages of the viral life cycle and host immunopathology. Key approaches include blocking viral entry and maturation by inhibiting host cell proteases (e.g., TMPRSS2) required for hemagglutinin cleavage (Baby et al., 2025; Hatesuer et al., 2013), as well as disrupting intracellular signaling cascades such as the Raf/MEK/ERK pathway to prevent the nuclear export of viral ribonucleoproteins (Schreiber et al., 2020; Schreiber et al., 2025). Parallel strategies focus on modulating host metabolic and post-translational processes, including the inhibition of dihydrofolate reductase (Tonelli et al., 2017) and the regulation of host ubiquitination machinery through antiviral E3 ligases like MARCH8 (Park et al., 2022). To counteract severe immunopathology, current interventions aim to fine-tune innate and adaptive immune responses using synthetic growth hormone-derived peptides such as LAT8881 (Harpur et al., 2023) and LAT9997 (West et al., 2024), or *Lycium barbarum* glycopeptides (Li et al., 2023), alongside mitigating cytokine storms (Liu et al., 2016) and inhibiting virus-induced platelet aggregation with natural coumarins like isofraxidin (Jin et al., 2020). Furthermore, host-targeted small interfering RNA (siRNA) combinations (Estrin et al., 2018) and the repurposing of immunomodulatory agents such as statins and angiotensin II receptor blockers (Fedson, 2013; Parihar et al., 2019) continue to gain traction as promising broad-spectrum adjuncts.

Among small-molecule scaffolds explored for antiviral and immunomodulatory potential, triazolo[1, 5-a]pyrimidine derivatives have attracted considerable attention due to their synthetic versatility and broad pharmacological profile (Baklykov et al., 2026). Substituted triazolo[1, 5-a]pyrimidines have demonstrated potent antiviral activity against HIV1 by inhibiting the ribonuclease H (RNase H) domain of HIV-1 reverse transcriptase in the low micromolar range (Desantis et al., 2020), as well as against influenza A and B viruses by disrupting the assembly of the PA-PB1 subunits of the viral RdRp complex (Massari et al., 2020; Pismataro et al., 2021). Notably, certain derivatives exhibit dual-acting properties; for instance, the compound Mol-5 inhibits dengue virus type 2 (DENV2) NS5 polymerase while concurrently attenuating virus-induced STAT1 activation and pro-inflammatory cytokine production without directly blocking canonical JAK/STAT signaling (Wan et al., 2020). More recent structure-activity relationship studies further underscore the anti-inflammatory and cytokine-modulating capacity of tailored [1, 2, 4]triazolo[1, 5-a]pyrimidine hybrids, demonstrating selective suppression of pro-inflammatory mediators such as IL-6, COX-2, 5-LOX, and reactive oxygen species (Elazony et al., 2026). Together, these properties highlight the triazolo[1,5-a]pyrimidine core as a promising platform for developing dual-acting or host-modulating therapeutics against viral respiratory infections.

Despite these advances, the potential of triazolo[1,5-a]pyrimidine derivatives to act strictly as host-directed immunomodulators, conferring protection *in vivo* without direct virucidal or *in vitro* antiviral activity, remains poorly understood. In this study, we investigate the mechanism of action of a novel triazolo[1, 5-a]pyrimidine derivative. Preliminary studies revealed a distinctive pharmacological profile: the compound demonstrates pronounced protective and anti-infective efficacy *in vivo* against experimental influenza infection, yet exhibits no direct antiviral activity in infected cell cultures *in vitro* (Makarov, unpublished data). These findings strongly indicate that the therapeutic effect is mediated through the host immune system. Here, we aim to identify the host cellular factors and signaling pathways involved in the immune response modulated by this novel triazolo[1, 5-a]pyrimidine derivative and to elucidate its impact on viral clearance and immune dynamics during respiratory viral infection.

## Materials and Methods

### Reagents, cells, and viruses

Compound 187 (7-amino-2-(methylthio)[1,2,4]triazolo[1,5-a]pyrimidine-6-carboxylic acid sodium salt) was provided by Dr. V. Makarov.

Murine macrophage RAW 264.7 (ATCC® TIB-71™) and MDCK (Madin-Darby canine kidney epithelial (ATCC® NBL-2™) cell lines were maintained in the following media (PanEco, Moscow, Russia): RPMI-1640 for RAW 264.7, and MEM for MDCK. All culture media were supplemented with 10% heat-inactivated fetal bovine serum (FBS; Biosera, Cholet, France), 100 U/mL penicillin, and 100 μg/mL streptomycin (PanEco). Cells were incubated at 37°C in a humidified atmosphere containing 5% CO₂ and were routinely tested to confirm the absence of *Mycoplasma* contamination. Upon reaching 80% confluency, cells were detached using 0.05% trypsin-EDTA solution (PanEco) for 3-10 min at 37 °C. Trypsinization was neutralized with complete growth medium, and cells were subcultured at split ratios ranging from 1:5 to 1:10. Cells up to passage 20 were used for all experiments. Prior to experimental treatments, cells were seeded into culture plates and incubated for 18-24h to allow attachment and recovery.

For animal infection, a mouse-adapted influenza A/California/04/2009 (pandemic H1N1 2009) virus was used. To prepare the infectious material, mice were inoculated intranasally with allantoic virus. After clinical signs of disease developed, the mice were euthanized, and lung tissue homogenate was obtained under sterile conditions. This homogenate was then used to inoculate 9-day-old chicken embryos, from which allantoic virus was harvested. After titration in mice, the virus was used to infect the animals. A single virus pool was used in the experiments. Aliquots were stored at -80° C, and the virus titer was 10⁷ TCID₅₀.

### Infection of Mice

Six-to-eight-week-old female BALB/c mice (initial body weight 12.0–14.0 g) were housed under standard laboratory conditions and studied under protocols approved by the Local Ethics Committee of the I.I. Mechnikov Research Institute for Vaccines and Sera (Protocol No. 14, dated December 3, 2024).

Mice were randomly divided into experimental groups (n = 15 per group; 10 mice monitored for survival and body weight dynamics, and 5 mice allocated for lung viral titer determination) and inoculated intranasally under anesthesia with 50 μL (25 μL per nostril) of mouse-adapted influenza virus A/California/04/2009 (pdm H1N1) at a lethal dose of 5xMLD_50_ (Median Lethal Dose) on Day 0.

Compound 187 was administered orally *via* intragastric gavage (200 μL) in sterile distilled water. For the standard prophylactic-therapeutic regimen, mice received compound 187 at doses of 50, 100, or 200 mg/kg/day starting 4h prior to viral inoculation, with treatment continued once daily for 5 consecutive days. Additionally, an extended prophylactic regimen was evaluated in which compound 187 (100 mg/kg/day) was administered starting 2 days prior to infection, followed by a dose 4 hours before inoculation, and continued once daily for 5 days post-infection. Oseltamivir (Tamiflu®, 20 mg/kg/day), administered orally once daily for 5 days, served as the positive control drug, while untreated infected mice served as the viral control group.

On day 5 post-infection (5 dpi), 5 mice from each group were humanely euthanized *via* cervical dislocation under ether anesthesia, and their lungs were aseptically removed. The lung tissues were homogenized in 1 mL of sterile cold 0.01 M PBS, clarified by centrifugation at 2000 × g for 10 min, and the supernatants were used to determine infectious viral titers in MDCK cells by endpoint dilution assay (as lgTCID_50_ (50% Tissue Culture Infectious Dose)/0.1 mL using the Reed–Muench method).

In the survival experiment, the remaining 10 mice per group were monitored daily for mortality and clinical signs for 14 dpi. Body weights were recorded prior to infection (Day 0) and every other day thereafter (2, 4, 6, 8, 10, 12, and 14 dpi). Mean survival time (MST) and protection index (PI) were calculated, and all surviving mice were humanely euthanized at the end of the experiment on 14 dpi.

### Treatment of mice with compound 187

Compound 187 was dissolved *ex tempore* in deionized water. Mice were randomly divided into four groups (n = 6 per group) and treated for 5 days: Group 1 (control): 0.5 ml of water daily; Group 2: 2 mg of 187 in 0.5 ml water, once daily; Group 3: 4 mg of 187 in 0.5 ml water, once daily; Group 4: 2 mg of 187 in 0.5 ml water, twice daily (morning and evening). Treatments were administered orally (*per os*) *via* a gastric gavage for 5 consecutive days.

Following the final treatment, animals were euthanized, lungs were harvested, immediately frozen in liquid nitrogen, and stored at -80° C until further RNA isolation and Western blot analysis.

To obtain the lavaged lung tissue, the animals (three mice from Group 3 and three control mice) were euthanized, and blood was collected from the vena cava. Then a cannula (Abbocath Venisystems, Italy) was inserted into the trachea, and the lungs were washed with 800 µL of DPBS (PanEco) twice. The lungs were perfused with 10 mL of DPBS using a 10-mL syringe *via* the left ventricle. Then the lungs were extracted as it was described earlier (Maslov et al., 2021) and stored at -80° C.

### Western blot assay

Western blot analyses were carried out using crude cell lysates of cell lines or tissue samples heated for 5 min at 95° C in 2xSDS sample buffer (100 mM Tris-HCl, pH 6.8, 4% SDS, 0.2% Bromophenol Blue, 20% glycerol, 200 mM DTT). Proteins were separated in 12% polyacrylamide gel and transferred to Hybond-P membrane (GE Healthcare, UK). Treatment with primary antibodies (anti-Actin, A2103, Sigma-Aldrich, USA, dilution 1:1000; anti-Viperin, PA5-23508, Invitrogen, USA, dilution 1:200; anti-HDAC2, ab16032, Abcam, UK, dilution 1:1000) was followed by the addition of secondary anti-rabbit IgG HRP-linked antibody (Cell Signaling, USA, 7074S). The membrane was visualized using the ImmunStar HRP Chemiluminescent kit (Bio-Rad, USA) and bands were detected in VersaDoc MP4000 imager (Bio-Rad, USA). Technical duplicates were used to ensure reproducibility. The relative densities of proteins were quantified by densitometry using the GelPro software.

### RNA isolation, cDNA synthesis and RT-qPCR

RNA was isolated by Trizol Reagent (Invitrogen, USA) following the phenol-chloroform extraction, then RNA samples were treated with Turbo DNase (Life Technologies, Carlsbad, CA, USA) to remove traces of genomic DNA. RNA quantity and purity were determined on a spectrophotometer, and its integrity was assessed by electrophoresis in 1% agarose gel. cDNA was synthesized from 1 mg of total RNA using oligo(dT) primer and SuperScript III reverse transcriptase (Life Technologies) according to the manufacturer’s protocol. The cDNA samples served as templates for RT-qPCR performed with qPCRmix-HS SYBR (Evrogen, Moscow, Russia) in a LightCycler 480 Real-Time PCR system (Roche, Switzerland) at the following conditions: 40 cycles at 95 °C for 20 s, 60 °C for 20 s, and 72 °C for 30 s. At least three biological replicates were used to ensure reproducibility, and the results were analyzed with LinRegPCR v 2014.6. The data were normalized against β-actin to correct for sample-to-sample variations, and relative expression ratios were calculated as described earlier (Ganger et al., 2017). The list of oligonucleotide primers is given in Supplementary Table 1.

### RNA-Seq and data analyses

#### Treatment of MDCK cells

MDCK were cultured under standard conditions and treated with compound 187 at concentration of 10 mg/ml for 3h. Untreated cells served as controls. The experiment was performed in three independent biological replicates. Samples (3–4 million cells per replicate) were lysed in Trizol Reagent (Invitrogen) following the standard chloroform-isopropanol extraction protocol. Poly(A) fractions were isolated with NEBNext Poly(A) mRNA Magnetic Isolation Module (New England BioLabs, USA). Depleted RNA samples were used to generate sequencing libraries with the NEBNext Ultra II Directional RNA Library Prep Kit (New England BioLabs) according to the manufacturer’s protocol. Sequencing was performed in triplicate using the Illumina NovaSeq6000 (SP-type, 150 bp paired-end reads; Illumina, San Diego, CA, USA).

After quality control evaluation using FastQC, RNA-seq reads were quantified with Salmon (Patro et al., 2017) against the *Canis lupus familiaris* Ensembl CanFam3.1 genome assembly. Transcript-level abundance estimates from Salmon quantification files were imported into R using the tximport package and analyzed for differential expression using DESeq2 (Love et al., 2014). Standard DESeq2 normalization was applied, and differential expression was assessed using the negative binomial model. Differentially expressed genes were identified using an adjusted *P*-value cutoff of 0.01 after Benjamini-Hochberg correction and an absolute log_2_ fold-change threshold of 1. Results without log_2_FC shrinkage were analyzed independently.

GO Biological Process enrichment analysis was performed in R using clusterProfiler and the org.Mm.eg.db annotation database. Differentially expressed genes were defined as genes with adjusted p-value ≤ 0.01 and |log_2_FoldChange| > 1. Entrez IDs were used for enrichment analysis, with all mapped genes from the differential expression table used as the background universe. *P*-values were adjusted using the Benjamini-Hochberg method, and redundant GO terms were collapsed using a semantic similarity cutoff of 0.8.

#### Lung tissues

Twelve paired-end poly(A)-enriched bulk RNA-seq libraries were analyzed. Lung tissues from BALB/c mice were collected either immediately after euthanasia (L) or following bronchoalveolar lavage and perfusion (E). For each tissue collection method, three biological replicates were included for both the compound 187-treated group and the water control group.

Read Processing and Expression Quantification. Paired-end reads (2 × 150 bp) were processed using the nf-core/rnaseq pipeline (v3.26.0). Adapter sequences and low-quality read ends were removed with Trim Galore (v2.1.0), and read quality before and after trimming was assessed using FastQC (v0.12.1). Reads were aligned to the mouse reference genome GRCm39 (Ensembl release 116 FASTA and GTF) using STAR (v2.7.11b). Library strandedness was verified using Salmon and RSeQC, while read duplication rates were evaluated with Picard and dupRadar. Quality control metrics were aggregated using MultiQC. Transcript-level fragment counts were estimated from STAR transcriptome alignments using Salmon (v1.10.3) and summarized to the gene level using tximport. The resulting TSV file deposited in GEO contains unnormalized estimated counts (retaining fractional values) across 78,348 genes and all 12 L and E libraries.

Differential Expression Analysis. Using the nf-core/differentialabundance pipeline (v2.0.0), genes with estimated counts ≥ 10 in at least three libraries of the input matrix were retained prior to subsetting for individual comparisons. Differential expression between the compound 187-treated group and the water control group was assessed separately for each tissue collection method using the Wald test in DESeq2 (v1.34.0). Estimated fragment counts were rounded to integers for modeling, and normalization accounted for effective transcript lengths.

Independent filtering and the Benjamini–Hochberg false discovery rate (FDR) correction were applied. Genes with an adjusted *p*-value < 0.01 and |log₂ fold change (FC)| ≥ 1 after *ashr* log₂FC shrinkage were considered differentially expressed, with positive log₂FC values indicating upregulation relative to the control. Variance-stabilizing transformation (VST) was applied to the count data for principal component analysis (PCA) and sample-to-sample distance heatmaps.

Functional Enrichment and Robustness Analysis. Gene Ontology (GO) enrichment analysis across Biological Process (BP), Cellular Component (CC), and Molecular Function (MF) categories was performed separately for upregulated and downregulated genes using clusterProfiler, with all tested annotated genes serving as the background. For Gene Set Enrichment Analysis (GSEA; fgseaMultilevel), genes with known symbols were ranked by their finite, non-zero Wald test statistic; for duplicate gene symbols, the entry with the largest absolute statistic was retained. GSEA was conducted against the Hallmark, Reactome, and GO collections from Mouse MSigDB (v2026.1.Mm), restricting gene set sizes to 15–500 genes and setting the random seed to 115. An FDR threshold of < 0.05 was applied for both GO over-representation and GSEA analyses. While all libraries were included in the primary analyses for L and E, the robustness of the L dataset results was verified by sequentially excluding libraries L_187_2 and L_187_3, which exhibited elevated rRNA content and read duplication rates.

The RNAseq data generated in this study are publicly available in the Gene Expression Omnibus (GEO) database under accession numbers GSE335030 (MDCK), GSE356106 (lungs).

#### Cholesterol Assay

RAW264.7 cells were seeded 24h before the experiment into flasks (12.5 cm², Costar, USA) in RPMI-1640 supplemented with 10% fetal calf serum (FCS), to reach 70% confluence at the beginning of the experiment. Compound 187, dissolved in PBS, was added to the flasks to final concentrations of 30 and 100 mg/mL, while the corresponding volume of PBS was added to the control flasks. After incubation for 10h and 27h, the medium was removed, the cells were washed with PBS, and 1.4 mL of Versene solution was added. The cells were mechanically detached from the flask surface using a cell scraper. A 0.1 mL aliquot of the cell suspension was used to determine the cell number by counting in Goryaev chamber. The remaining 1.3 mL was centrifuged at 5 × 10³ rpm for 5 min, and the cell pellet was used for lipid extraction followed by chromatographic analysis.

For cell lysis, 0.5 mL of water was added to the pellet, and the samples were vortexed for 1 min. The samples were then centrifuged at 13.2 × 10³ rpm for 5 min, and the supernatant was removed. To the resulting samples, 0.5 mL of a chloroform-methanol-water mixture (5:4:1, v/v/v) was added. The samples were vortexed for 1 min, sonicated in an ultrasonic bath for 1h, vortexed again for 1 min, and centrifuged at 3 × 10³ rpm for 30 min. A 350 µL aliquot of the middle phase was collected from the phase-separated mixture and dried in a vacuum centrifugal concentrator. Immediately before chromatographic analysis, the dried residue was dissolved by vortexing for 1 min in 50 µL of a chloroform-methanol-water mixture (5:4:1, v/v/v) and centrifuged at 3 × 10³ rpm for 20 min. A 20 µL aliquot of the resulting solution was used for analysis.

HPLC was performed using the JETchrom chromatographic system (PortLab, Russia) equipped with UV detector and the Sedex-LC LT-ELSD light scattering detector (Sedere, France). Chromatographic data were collected and processed using the MultiChrom 3.4 software (Ampersend, Russia). HPLC was performed on a Luna 5 μm C8(2) 100Å column, 250 × 4.6 mm (Phenomenex, USA) using a mobile phase containing *iso*-propanol−acetonitrile−H_2_O, 6:3:1 (vol.), at a flow rate of 1 mL/min. The column temperature was set at 28 °C, the monitoring wavelength at 206 nm.

#### Confocal microscopy

RAW 264.7 cells cultured in RPMI-1640 medium supplemented with 10% FCS at 37 °C in a humidified atmosphere containing 5% CO₂. For fluorescence microscopy, the cells were seeded at a density of 5 × 10⁴ cells per coverslip onto sterile glass coverslips (18 × 18 mm; Menzel-Gläser, Thermo Fisher Scientific, Schwerte, Germany) placed in 6-well plates (Costar), and incubated for 18h. Prior to live-cell staining, the cells were washed once with pre-warmed phosphate-buffered saline (PBS, pH 7.4) without prior fixation. To visualize lipids, macrophages were incubated with the lipophilic dye BODIPY 493/503 (D3922 Thermo Fisher Scientific, USA) at a final concentration of 5 μg/mL for 30 min at 37 °C in the dark. Cell nuclei were stained with Hoechst 33342 (final concentration 2 μg/mL), which was added directly to the staining medium during the final 5 min of incubation. Following incubation, the cells were washed with pre-warmed PBS to remove excess unbound dye and immediately mounted for live-cell imaging. Images were acquired using an Eclipse TE2000 confocal laser scanning microscope (Nikon, Tokyo, Japan). BODIPY 493/503 fluorescence was detected in the green channel (ex 488/em 590 nm), while Hoechst 33342-stained nuclei were visualized in the blue channel (ex 408/em 515 nm).

#### Statistical analysis

Statistical analysis was performed with ANOVA test and Student’s t-test using GraphPad Prism8.0 software (GraphPad Software, San Diego, CA). All results were presented as the mean ± SD of three independent experiments. P < 0.05 was considered to indicate statistically significant differences.

## Results

### 1. Antiviral efficacy of compound 187 (7-amino-2-(methylthio)[1,2,4]triazolo[1,5-a]pyrimidine-6-carboxylic acid sodium salt) against influenza A virus *in vivo*

The anti-IAV efficacy of compound 187 (hereinafter referred to as 187) *in vivo* was evaluated using a lethal mouse pneumonia model induced by mouse-adapted influenza virus A/California/04/2009 (H1N1) at an infectious dose of 5xMLD_50_. In the untreated control group, infection resulted in 80% mortality by 14 days post-infection (dpi), with a mean survival time (MST) of 8.8 days. Oral administration of the positive control drug oseltamivir (20 mg/kg/day for 5 days) significantly increased the survival rate to 80% (p = 0.005163), yielding a protection index (PI) of 75% and extending the MST 1.3-fold to 12.2 days.

Treatment with compound 187 protected mice against lethal IAV challenge in a dose- and regimen-dependent manner. Remarkably, oral administration of compound 187 at 100 mg/kg/day initiated 4h prior to viral inoculation and continued for 5 days demonstrated the highest therapeutic efficacy, significantly increasing the survival rate to 70% compared with the viral control group (p = 0.023939). This regimen achieved a PI of 62% and prolonged the MST to 11.0 days, which was comparable to the protective effect of oseltamivir. Administration of compound 187 at a lower dose of 50 mg/kg/day (starting 4 h before infection) or at 100 mg/kg/day under an extended prophylactic schedule (initiated 2 days prior to infection) resulted in a 50% survival rate (PI = 37%) and increased MST to 10.8 and 10.4 days, respectively, although these survival differences did not reach statistical significance (p = 0.17688). Increasing the dose to 200 mg/kg/day did not further improve clinical outcomes, resulting in a 40% survival rate (PI = 25%, p = 0.355346) and an MST of 10.2 days.

In addition, body weight dynamics were monitored throughout the 14-day observation period. Following an initial slight weight gain during the first 2 dpi, infected mice in all groups experienced progressive weight loss from 4 to 8 dpi, with surviving animals beginning to recover weight from 10 dpi onward. Mice in the viral control group exhibited severe body weight loss reaching -25.5%. In contrast, treatment with compound 187 at 50 mg/kg/day and 100 mg/kg/day (4 h pre-infection regimen) significantly attenuated infection-induced weight loss to --15.6% (p = 0.01865) and -14.4% (p = 0.01732), respectively, matching the effect of oseltamivir (-15.9%, p = 0.004811). Significant mitigation of weight loss was also observed in the extended prophylactic 100 mg/kg/day group (-16.3%, p = 0.007268), whereas the 200 mg/kg/day group showed pronounced weight loss (-23.4%, p = 1) similar to the untreated control.

Besides improving clinical parameters, oral administration of compound 187 suppressed viral replication in the lungs at 5 dpi. While the viral control group exhibited a high pulmonary viral titer of 6.8±0.36 lgTCID_50_/mL, treatment with compound 187 at 100 mg/kg/day (4 h pre-infection) significantly reduced the lung viral load by more than twice, to 4.5±0.9 lgTCID50/mL, approaching the reduction achieved by oseltamivir 3.5±0.8 lgTCID_50_/mL. Lower viral titers were also observed in the 50 mg/kg/day (5.0±2.0 lgTCID_50_/mL) and extended prophylactic 100 mg/kg/day (5.4±1.0 lgTCID_50_/mL) groups. Notably, the 200 mg/kg/day dose markedly inhibited pulmonary viral replication (4.3±0.8 lgTCID_50_/mL) despite its limited effect on survival and weight loss, suggesting potential compound-related toxicity at this elevated dose in infected mice.

In summary, these results demonstrate that compound 187 effectively inhibits lethal IAV infection and reduces pulmonary viral burden *in vivo*, with the 100 mg/kg/day regimen (initiated 4 h prior to infection) showing optimal efficacy comparable to oseltamivir. The results are summarized in Figure 1 and Table 1.

**Figure 1.**
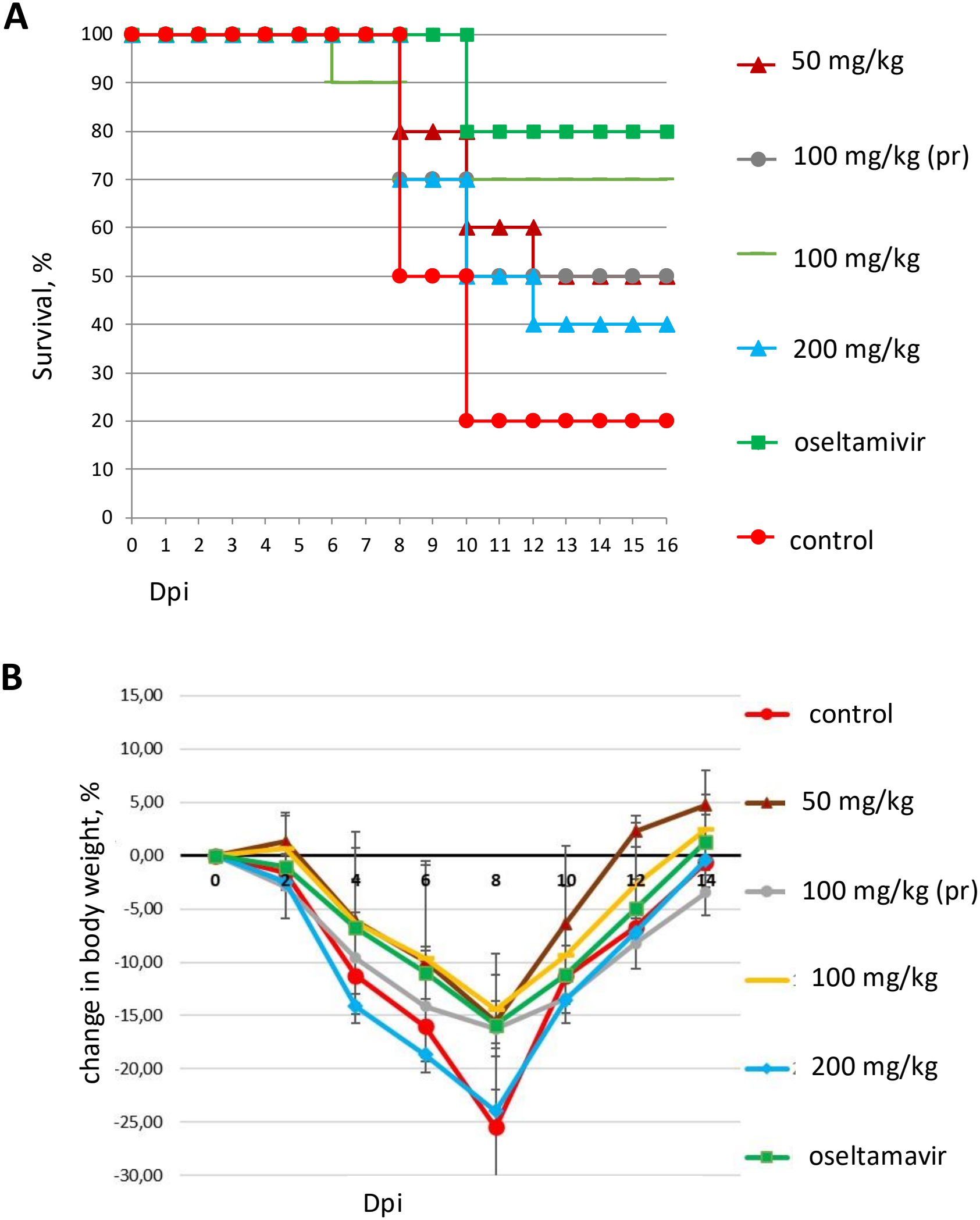
Compound 187 protects mice against lethal influenza A/California/04/2009 (H1N1) challenge. Female BALB/c mice were intranasally inoculated with 5xMLD_50_ of mouse-adapted A/California/04/2009 (H1N1) on Day 0 and treated orally once daily for 5 days with compound 187 (50, 100, or 200 mg/kg/day starting 4 h prior to infection, or 100 mg/kg/day starting 2 days prior to infection) or oseltamivir (20 mg/kg/day). (A) Kaplan–Meier survival curves of IAV-infected mice (n = 10 per group), monitored daily for 16 days post-infection (dpi). (B) Body weight dynamics of infected mice (n = 10 per group), recorded every two days and expressed as a percentage of initial pre-infection body weight (Day 0).

**Table 1.** *In vivo* antiviral efficacy of compound 187 against lethal influenza A/California/04/2009 (H1N1) infection in mice.

| Group / Regimen | Survival (Alive/Total) | Survival Rate (%) | MST (days) | Protection Index (%) | Body Weight Change on Day 10 (%) | Pulmonary Viral Titer on Day 5 (lgTCID<sub>50</sub>/mL) |
|---|---|---|---|---|---|---|
| Viral control (untreated) | 2/10 | 20 | 8.8 | - | -25.5 | 6.8±0.36 |
| Compound 187, 50 mg/kg/day (-4 h p.i., 5 days) | 5/10 (p = 0.1768) | 50 | 10.8 | 37 | -15.6 (p = 0.0186)* | 5.0±2.0 |
| Compound 187, 100 mg/kg/day (-2 d p.i., 5 days) | 5/10 (p = 0.1768) | 50 | 10.4 | 37 | -16.3 (p = 0.0072)* | 5.4±1.0 |
| Compound 187, 100 mg/kg/day (-4 h p.i., 5 days) | 7/10 (p = 0.0239)* | 70 | 11.0 | 62 | -14.4 (p = 0.0173)* | 4.5±0.9 |
| Compound 187, 200 mg/kg/day (-4 h p.i., 5 days) | 4/10 (p = 0.3553) | 40 | 10.2 | 25 | -23.4 (p = 1.0) | 4.3±0.8 |
| Oseltamivir, 20 mg/kg/day (5 days) | 8/10 (p = 0.0051)* | 80 | 12.2 | 75 | -15.9 (p = 0.0048)* | 3.5±0.8 |

\*Statistically significant difference compared with the untreated viral control group (p < 0.05, Mann–Whitney U test). MST: mean survival time; p.i.: post-infection (or prior to infection for -4 h and -2 d).

### 2. Transcriptomic Profile of MDCK Cells Treated with Compound 187

To understand the cellular mechanisms of action of compound 187 and its impact on the metabolic and antiviral systems of the host cell, we performed RNA sequencing (RNA-seq) on Madin-Darby canine kidney (MDCK) cells, a widely used standard cell line for investigating antiviral compounds, following a 3-hour incubation of these cells with 187.

Overall transcriptomic analysis revealed that the profiles of 187-treated cells and untreated control cells were highly similar, suggesting a favorable safety profile with minimal global cellular changes. However, differential expression analysis identified four genes whose transcription was downregulated more than 4-fold upon treatment with 187. Among these, three functionally annotated genes are critically involved in cell-mediated immunity and antiviral defense:

- *Rsad2*: Encodes Radical S-adenosyl methionine domain-containing 2 (Viperin), a well-known virus-inhibitory protein that restricts a wide range of viral pathogens, including the influenza virus (Cui et al., 2025).
- *Ido1*: Encodes indoleamine 2,3-dioxygenase 1, an enzyme critical for immune modulation and T cell regulation (Munn and Mellor, 2013).
- *Cxcl10*: Encodes C-X-C motif chemokine 10, a pro-inflammatory cytokine responsible for peripheral immune cell recruitment and apoptosis regulation during viral challenge (Ichikawa et al., 2013; Liu et al., 2011).

### 3. Western Blot Analysis of Viperin Expression in Mouse Lung Tissue

Based on the transcriptomic down-regulation of *Rsad2* observed *in vitro*, we next verified whether сompound 187 modulates viperin expression *in vivo*. Mice received a 5-day course of сompound 187 orally in various dosing regimens: 2 mg once daily (Group 2), 4 mg once daily (Group 3), and 2 mg twice daily (Group 4). We tested viperin expression on transcriptomic and proteomic levels in lung tissue, the primary site of influenza pathology. We didn’t detect any changes in transcription level of *Rsad2* (data not shown). Western blot analysis revealed that compound 187 alters viperin accumulation, displaying dose-dependent regulatory patterns. The most pronounced and statistically significant reduction in viperin amount was observed in the group treated with a single daily dose of 4 mg (*p* ≤ 0.01; Group 3). A lower single dose of 2 mg produced a less prominent decline, while the split dose (2 mg twice daily) resulted in heterogeneous effects. The results are presented in Figure 2.

**Figure 2.**
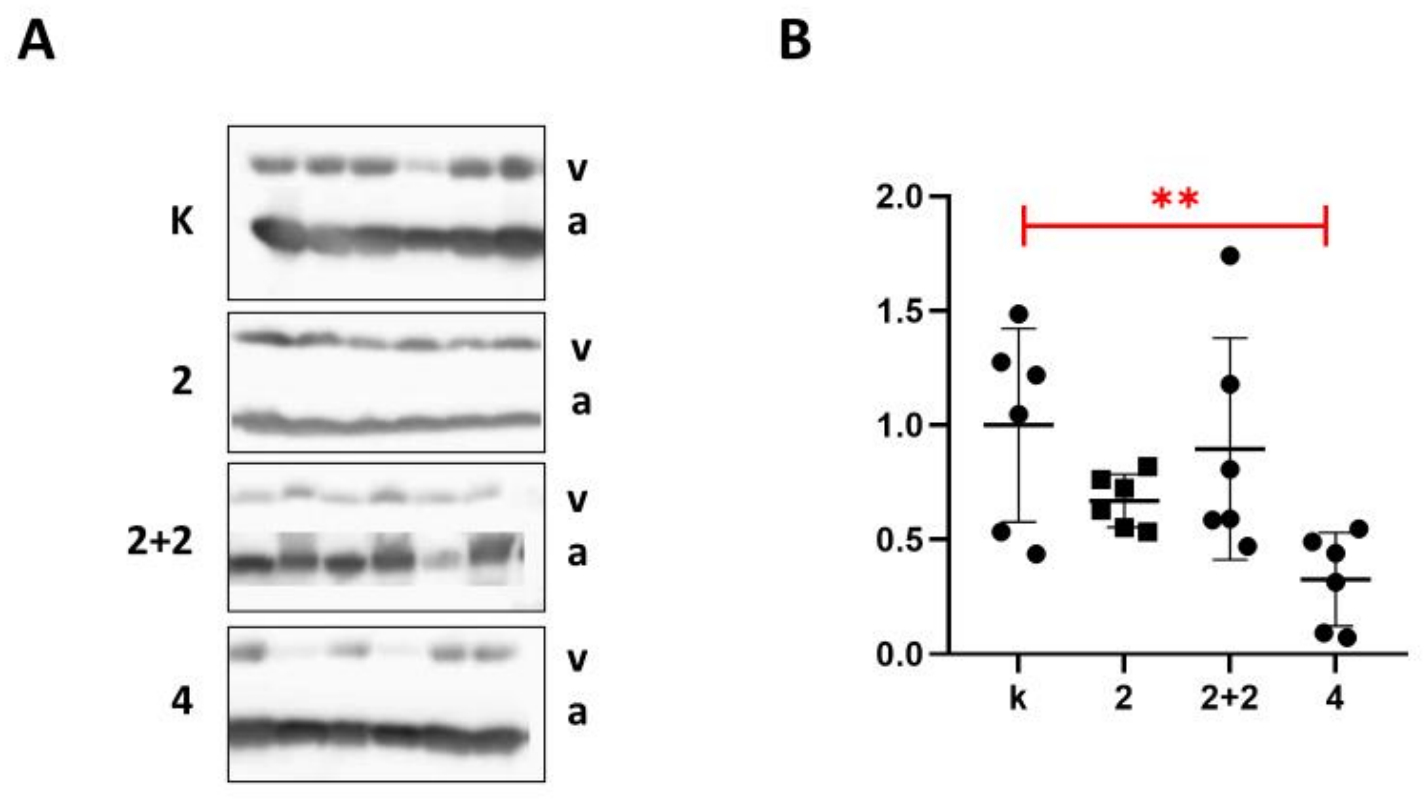
Relative viperin levels in lungs of mice during a 5-day course of compound 187 at doses of 2 mg once daily (2), 4 mg once daily (4), and 2 mg twice daily (2+2), k - control. (A) Western blot of lungs of mice with anti-viperin (V) and anti-actin beta (a) antibodies. (B) Results of Western blot signals processing. The signal intensity with anti-viperin antibody was determined relative to the signal intensity with anti-β-actin antibody. ** - p value ≤ 0.01.

### 4. Transcriptomic Landscape and Functional Enrichment Analysis of Mouse Lung Tissue under Compound 187 Treatment

To systematically unravel the molecular cascades and functional pathways modulated by Compound 187 *in vivo*, we performed high-throughput RNA-seq analysis on lung tissues extracted from the treated mice. Differentially expressed genes (DEGs) profiling revealed a selective yet robust transcriptomic shift, highlighting specific clusters of highly altered protein-coding genes, long non-coding RNAs (lncRNAs), and small nuclear RNAs (snRNAs). The list of DEGs is given in Supplementary Table 2, “L *vs* control”.

#### 4.1. Functional enrichment analysis of upregulated genes

Gene Ontology (GO) enrichment analysis of upregulated genes (Supplementary Table 3, “L vs control”, Figure 3) highlighted biological processes associated with lipid metabolism and transport, circulatory function, and cell adhesion. Lipid-related terms included lipid storage (GO:0019915), regulation of cholesterol metabolic process (GO:0090181), regulation of steroid metabolic process (GO:0019218), cholesterol efflux (GO:0033344), reverse cholesterol transport (GO:0043691), and plasma lipoprotein particle remodeling (GO:0034369). These overlapping categories were represented by *Apoa1*, *Apob*, *Abcg1*, and *Ces1c*, with additional contributions from *Bmp6* and *Rnf213*. Enrichment was also observed for phospholipid homeostasis (GO:0055091), organic hydroxy compound biosynthetic process (GO:1901617), organic hydroxy compound transport (GO:0015850), cellular response to lipoprotein particle stimulus (GO:0071402), and cellular response to carbohydrate stimulus (GO:0071322).

**Figure 3.**
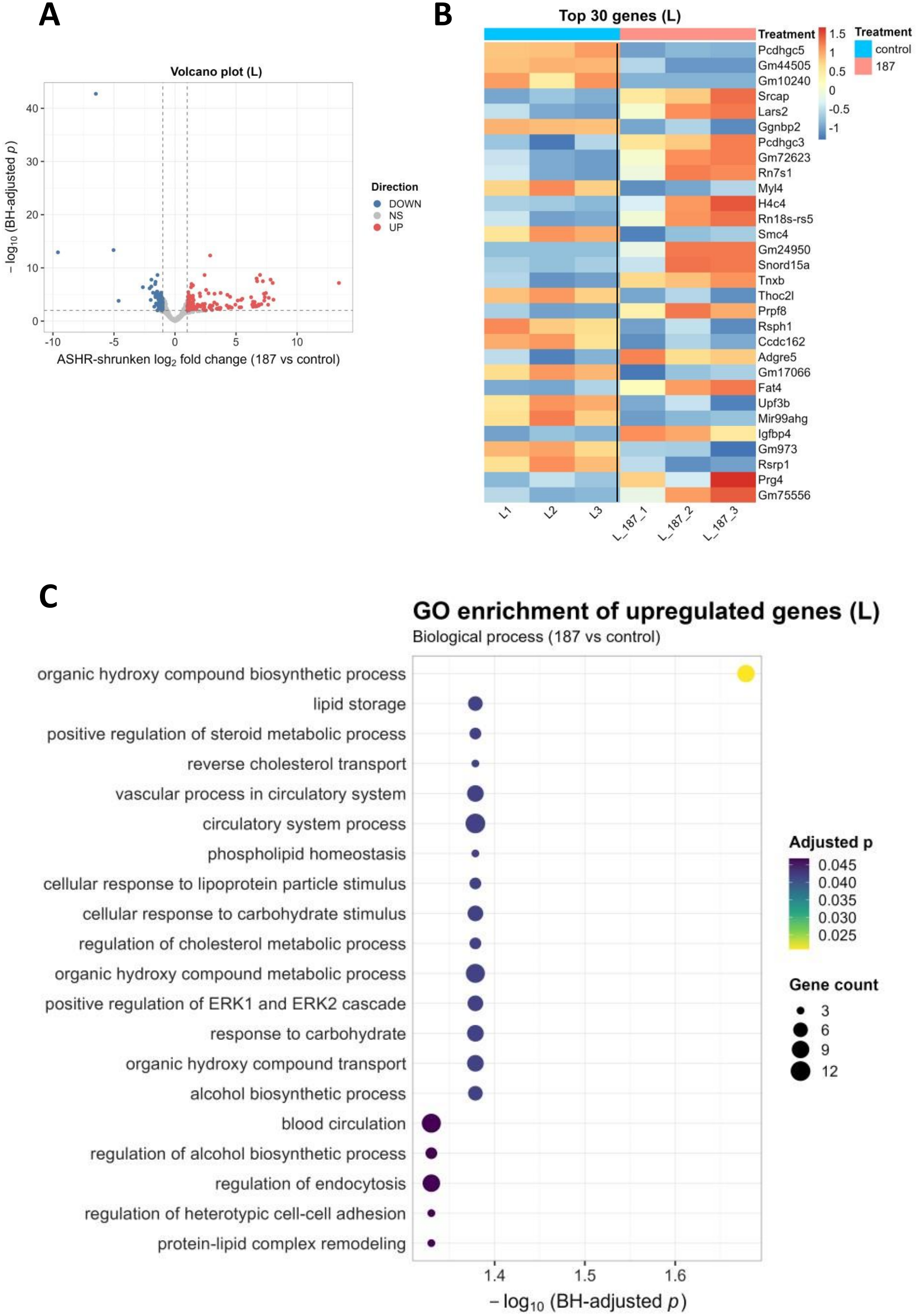
Transcriptional changes in whole lungs of mice treated with compound 187. (A) Volcano plot of DEGs showing expression changes in lungs between 187-treated and control mice. DEGs (|log_2_FC| ≥1, p.adj < 0.01) are shown in red (upregulated) and blue (downregulated). (B) Heatmap showing top 30 DEGs. (C) Functional category enrichment analysis of upregulated DEGs. The size of each bubble indicates the number of genes associated with the respective pathway, whereas color intensity represents statistical significance based on the false discovery rate (FDR).

Vascular and circulatory processes constituted another prominent group of enriched biological processes. The terms vascular process in circulatory system (GO:0003018), circulatory system process (GO:0003013), and blood circulation (GO:0008015) included *Cps1*, *Fgb*, *Svep1*, *Slc6a4*, *Ace*, *Bmp6*, and *Plec*, among other genes. Additional enriched categories comprised positive regulation of ERK1 and ERK2 cascade (GO:0070374), represented by *Fgb*, *Tek*, *Gpnmb*, *Arrb1*, *Flt4*, *Alox15*, and *Myh9*, as well as regulation of endocytosis (GO:0030100), regulation of heterotypic cell-cell adhesion (GO:0034114), and cell-substrate junction assembly (GO:0007044).

Cellular component analysis identified enrichment of chromatin-associated structures, including nucleosome (GO:0000786), protein-DNA complex (GO:0032993), CENP-A containing nucleosome (GO:0043505), CENP-A containing chromatin (GO:0061638), and chromosome, centromeric core domain (GO:0034506). These terms were represented by histone genes, including *H2ac20*, *H2bc18*, *H1f3*, *H1f4*, *H4c14*, *H4c4*, and *H4c3*. Cytoskeletal and adhesion-associated compartments were also enriched, including actin cytoskeleton (GO:0015629), focal adhesion (GO:0005925), cell-substrate junction (GO:0030055), stress fiber (GO:0001725), and cell leading edge (GO:0031252). Related enrichment involved myofibril (GO:0030016), sarcomere (GO:0030017), contractile muscle fiber (GO:0043292), and sarcoplasm (GO:0016528), with contributions from *Dst*, *Klhl41*, *Tnnt1*, *Atp2a1*, *Flnb*, and *Plec*. Lipid-associated compartments included lipid droplet (GO:0005811), chylomicron (GO:0042627), and low-density lipoprotein particle (GO:0034362).

Collectively, the enrichment profile associated the upregulated gene set with lipid handling and homeostasis, vascular processes, and chromatin-, cytoskeleton-, and adhesion-related functions.

#### 4.2. Functional enrichment analysis of downregulated DEGs

Gene Ontology (GO) enrichment analysis of downregulated genes predominantly highlighted cilium-related biological processes (Supplementary Table 3, “L vs control”, Figure 3). Enriched terms included cilium movement (GO:0003341), cilium organization (GO:0044782), cilium movement involved in cell motility (GO:0060294), cilium or flagellum-dependent cell motility (GO:0001539), and cilium-dependent cell motility (GO:0060285). These overlapping categories were primarily represented by *Dnai3*, *Dnai1*, *Ift81*, *Cfap251*, *Cfap44*, and *Rsph1*. Additional genes contributing to cilium organization included *Cimap3*, *Ccdc113*, *Kif19a*, and *Ccdc88c*.

A second group of enriched cellular components comprised nuclear and chromosome-associated compartments. Nuclear matrix (GO:0016363) and nuclear periphery (GO:0034399) were represented by *Prpf40a*, *Lrif1*, *Tep1*, *Arid2*, and *Hnrnpm*. Additional terms included nuclear chromosome (GO:0000228), chromosomal region (GO:0098687), and chromosome, telomeric region (GO:0000781), involving overlapping subsets of *Lrif1*, *Smc4*, *Kmt2e*, *Hdac2*, *Baz1a*, *Rsph1*, *Thoc2l*, *Tep1*, and *Arid2*.

Enrichment was also observed for nuclear speckles (GO:0016607), represented by *Cir1*, *Prpf40a*, *Smc4*, *Kmt2e*, *Zfp638*, *Pabpn1*, and *Luc7l3*. Spliceosome-associated components included U2-type prespliceosome (GO:0071004), prespliceosome (GO:0071010), and U1 snRNP (GO:0005685), each represented by *Prpf40a* and *Luc7l3*.

Collectively, the downregulated gene set was primarily associated with ciliary organization and motility, alongside enrichment of nuclear, chromosome-associated, and pre-mRNA splicing-related components.

#### 4.3. Compound 187 treatment is associated with altered expression of non-coding RNA transcripts in lungs

Among the differentially expressed genes, 20 transcripts were annotated as long non-coding RNAs (lncRNAs), of which 12 were upregulated and 8 were downregulated.

Several of the differentially expressed transcripts have prior associations with viral infection or antiviral immune signaling. *Lncpint* has been shown to support type I interferon responses (Enguita et al., 2022) and restrict hepatitis C virus replication in infected hepatocytes (Khatun et al., 2021), although its role in influenza A virus infection remains to be established. H19 encodes a conserved, stress- and infection-responsive long non-coding RNA that modulates pulmonary inflammation, epithelial barrier integrity, and tissue remodeling during acute lung injury and respiratory viral infections (Josset et al., 2014; Xie et al., 2022). *Carmn,* the host long non-coding RNA transcript of the vascular-enriched miR-143/miR-145 cluster, is a key regulator of vascular smooth-muscle cell homeostasis, phenotypic switching, and inflammatory vascular remodeling (Vacante et al., 2021), *Rny1* encodes a conserved small non-coding Y RNA (Ro60-associated Y1 RNA) that participates in cellular stress responses, ribonucleoprotein quality control, and innate immune signaling, including TLR7-mediated sensing *via* extracellular vesicles (Driedonks and Nolte-’t Hoen, 2019), and is directly targeted by the influenza A virus nucleoprotein to modulate host RIG-I-dependent antiviral recognition (Ledwith et al., 2026). The remaining *Gm* transcripts are poorly characterized.

These findings indicate that compound 187 broadly modulates the pulmonary non-coding transcriptome, including lncRNAs with potential relevance to antiviral signaling, inflammation, and tissue-remodeling responses.

### 5. Epigenetic changes following by Compound 187 treatment

Cellular component enrichment analysis of mouse lung tissue treated with compound 187 identified a marked shift toward chromatin-associated structures, including nucleosomes (GO:0000786), protein-DNA complexes (GO:0032993), CENP-A-containing nucleosomes (GO:0043505), CENP-A-containing chromatin (GO:0061638), and the chromosome centromeric core domain (GO:0034506) (Supplementary Table 3, “L vs control”). These terms were predominantly represented by histone genes, including *H2ac20*, *H2bc18*, *H1f3*, *H1f4*, *H4c14*, *H4c4*, and *H4c3*, several of which were upregulated by up to 20-fold. In addition, a more-than-twofold decrease in the expression of *Hdac2* (log_2_FC=-1,12, padj=1,59E-04), which encodes histone deacetylase 2, was observed. This finding was confirmed at both the mRNA and protein levels by RT-qPCR and Western blotting, although on the threshold of statistical significance (Figure 4). Because HDAC2 deacetylates core histones and contributes to chromatin remodeling and transcriptional repression, its downregulation may indicate altered chromatin accessibility and transcriptional regulation in the treated cells.

**Figure 4.**
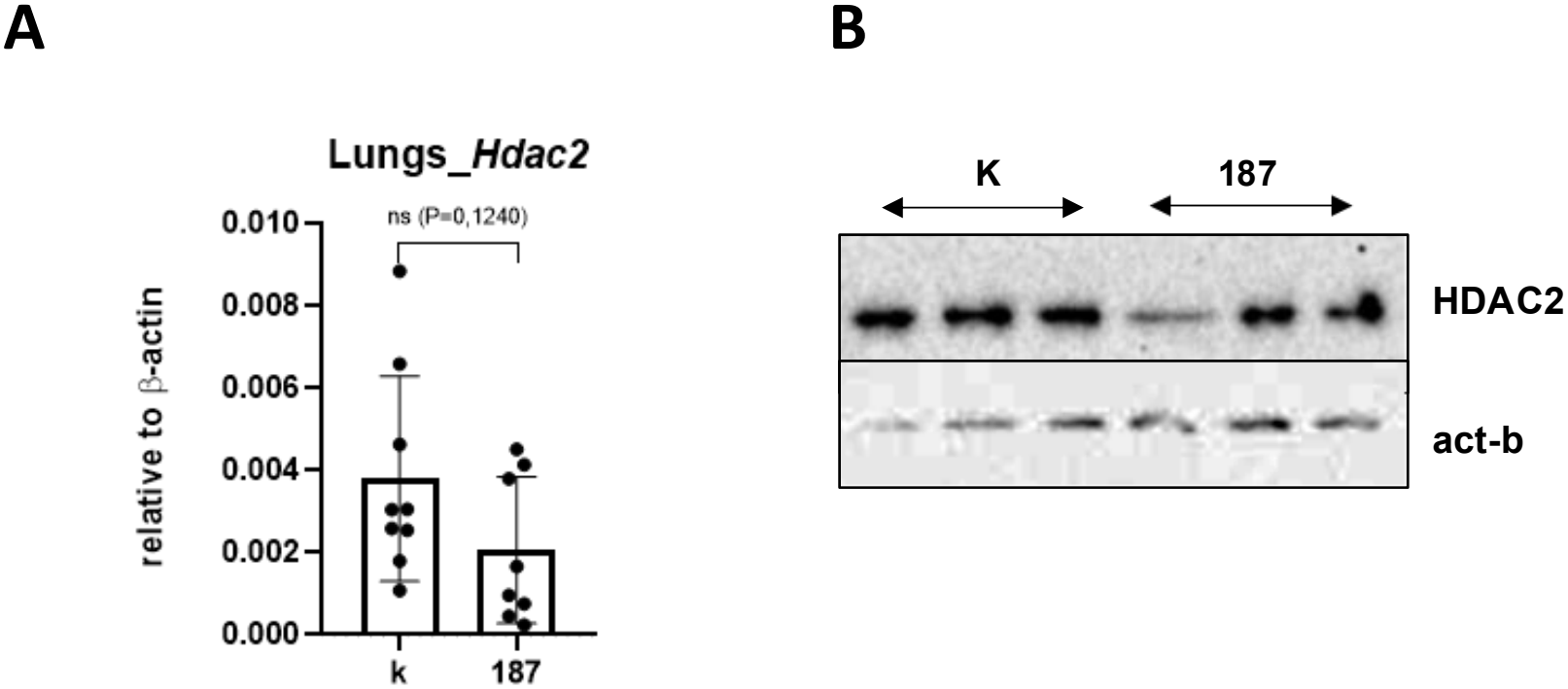
(A) Transcription level of *Hdac2* in lungs (designated as “L”) of mice treated with compound 187 (designated as “187”) and without treatment (“k”). Transcription levels were determined by RT-qPCR and normalized to that of b-actin mRNA. The data are presented as the mean ± SD; ns - non significant. (B) Western blot of lungs with anti-HDAC2 and anti-actin beta antibodies.

### 6. Transcriptomic Landscape and Functional Enrichment Analysis of Lavaged Lung Tissue under Compound 187 Treatment

To minimize transcriptomic confounding from luminal immune cells, lavaged lung tissues were harvested for RNA-seq, yielding an alveolar macrophage-depleted, parenchymal-enriched transcriptional profile. Transcriptomic analysis of treated *vs* untreated with сompound 187 identified mainly down-regulated DEGs. The details of analysis are given in Figure 5 (A-C) and Supplementary Table 2, “E *vs* control”. Among them, *Cxcl2* showed reduced expression, indicating that treatment with compound 187 was associated with suppression of a chemokine-related epithelial transcriptional response. Additional regulated protein-coding genes included *Adamts15*, *Irf2bp2*, *Ddit4*, *Per1*, *Csrnp1*, *Mcf2l*, *Sema6b*, *Cdkn1a*, *Rtn4rl2*, *Cebpd*, *Chrm3*, and *Lars2*. The decreased expression of *Ddit4*, *Cdkn1a*, *Cebpd*, and *Per1* suggests that compound 187 may affect epithelial pathways associated with cellular stress adaptation, cell-cycle regulation, transcriptional control, and circadian-associated gene expression.

**Figure 5.**
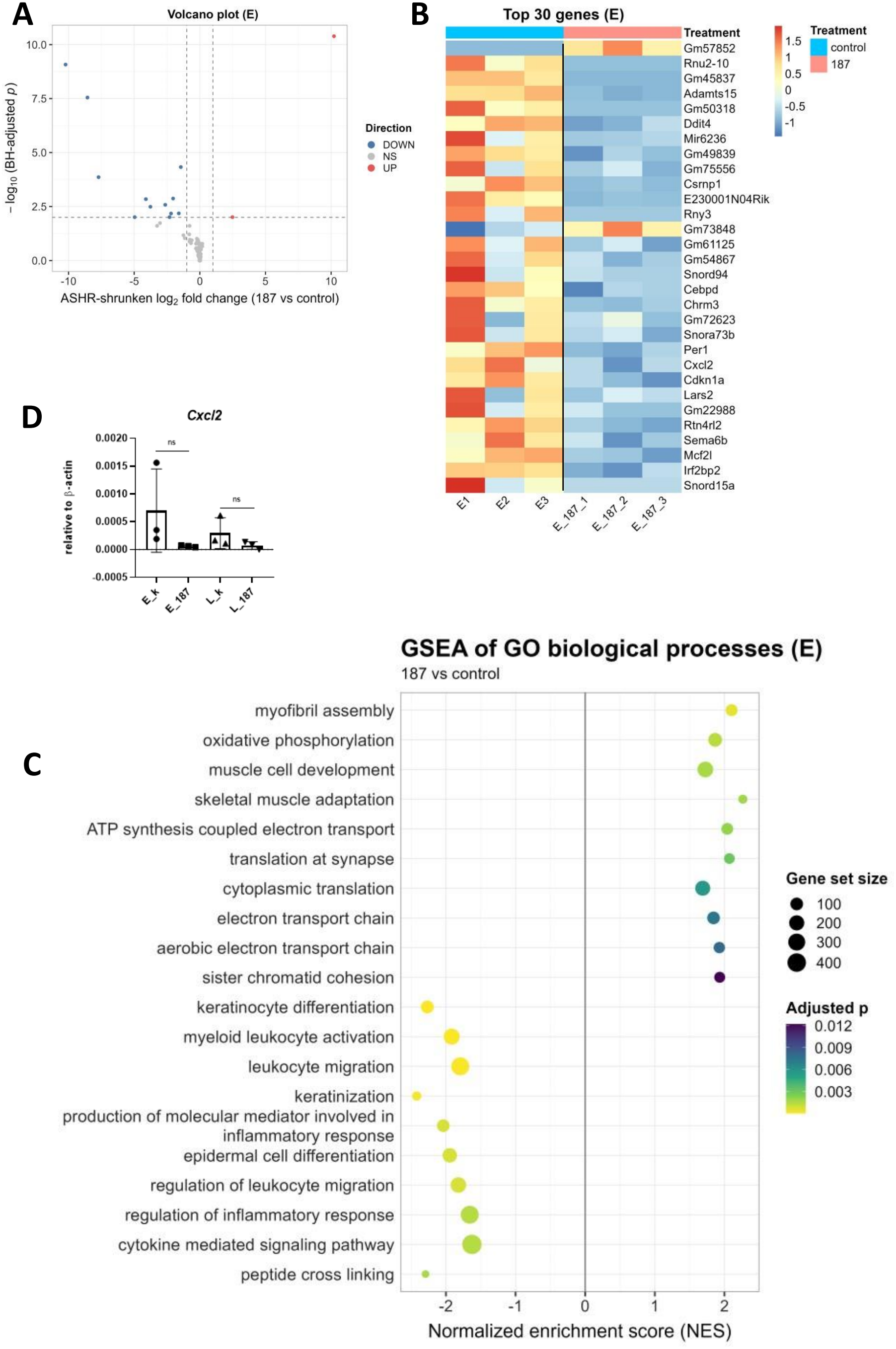
Transcriptional changes in post-lavaged lungs of mice treated with compound 187. (A) Volcano plot of DEGs showing expression changes in post-lavaged lungs between 187-treated and control mice. DEGs (|log_2_FC| ≥1, p.adj < 0.01) are shown in red (upregulated) and blue (downregulated). (B) Heatmap showing top 30 DEGs. (C) Functional category enrichment analysis of upregulated DEGs. The size of each bubble indicates the number of genes associated with the respective pathway, whereas color intensity represents statistical significance based on the false discovery rate (FDR). (D) Transcription level of Cxcl2 in lungs (designated as “L”) and post-lavage lungs (“E”) of mice treated with compound 187 (designated as “187”) and without treatment (“k”). Transcription levels were determined by RT-qPCR and normalized to that of b-actin mRNA. The data are presented as the mean ± SD; ns - non significant.

Functional annotation of the down-regulated genes indicated that compound 187-associated transcriptional changes were principally related to chemokine-mediated inflammatory signaling, cellular stress adaptation, cell-cycle control, circadian regulation, and epithelial/tissue-remodeling processes (Supplementary Table 3, “E *vs* control”, Figure 3). The down-regulation of *Ddit4* and *Cdkn1a* suggested modulation of stress-responsive growth-control pathways. DDIT4/REDD1 is induced by cellular stress and negatively regulates mTOR signaling (Sofer et al., 2005), whereas CDKN1A/p21 is a key mediator of p53-dependent G1 cell-cycle arrest (Engeland, 2022). Their coordinated reduction may therefore reflect altered epithelial stress adaptation, metabolic checkpoint activity, and cell-cycle regulation in response to compound 187.

Reduced expression of *Cxcl2* was consistent with attenuation of chemokine signaling and neutrophil recruitment. In mice, CXCL2 acts through CXCR2 and contributes to neutrophil trafficking; epithelial CXCL2 expression has also been linked to pulmonary inflammation during influenza virus infection (Lamichhane and Samarasinghe, 2019; Tavares et al., 2017). Thus, *Cxcl2* down-regulation may indicate a reduced epithelial capacity to promote CXCR2-dep endent neutrophil chemotaxis following treatment with compound 187. In lavaged lung tissue treated with the antiviral agent in the absence of infection, the coordinated downregulation of *Cxcl2* alongside *Cebpd*, *Chrm3*, and *Cdkn1*a points to a direct suppression of baseline pro-inflammatory and stress-induced signaling in the pulmonary epithelium. Specifically, reduced expression of the transcription factor *Cebpd* (a direct activator of the *Cxcl2* promoter, (Guo et al., 2026)) and the muscarinic receptor *Chrm3* (which mediates cholinergic MAPK/NF-κB activation and neutrophil chemokine release in airway epithelial cells (Lu et al., 2016)) directly attenuates *Cxcl2* transcription.

Using RT-qPCR, we evaluated *Cxcl2* expression in lavaged lung tissue and whole lungs after compound 187 administration and observed a similar trend toward downregulation in both sample types (Figure 5D).

Finally, the DEG set included multiple non-coding RNAs and poorly characterized transcripts, including *Mir6236*, *Rnu2-10*, *Rny3*, *Snord94*, *Snord15a*, *Snora73b*, and several *Gm* loci. Their coordinated decrease suggests that compound 187 may additionally affect RNA processing, small-RNA-associated regulation, or post-transcriptional control mechanisms.

### 7. Modulation of Lipid Metabolism and Cholesterol Efflux

Transcriptomic analysis of whole lung tissue revealed substantial changes in pathways governing lipid metabolism and cholesterol efflux. Specifically, the expression of *Apoa1*, *Abcg1*, *Apob*, *Ces1c*, and *Bltp1* was altered. These transcriptional changes suggest altered intracellular lipid handling and cholesterol efflux capacity, potentially including increased hydrolysis of cholesteryl esters and triglycerides (*Ces1c*) and intermembrane lipid transfer (*Bltp1*).

To validate these findings, we performed RT-qPCR to assess *Apoa1*, *Apob*, and *Abcg1* mRNA levels in whole lung tissue and lavaged lung tissue. Because *Apoa1* and *Apob* showed very low basal expression, their transcripts were near the limit of detection and could not be reliably quantified; consequently, between-group comparisons were not interpretable. In contrast, *Abcg1* showed a distinct pattern (Figure 6A,B): its expression was significantly increased in whole lung tissue but significantly decreased in lavaged lung tissue.

**Figure 6.**
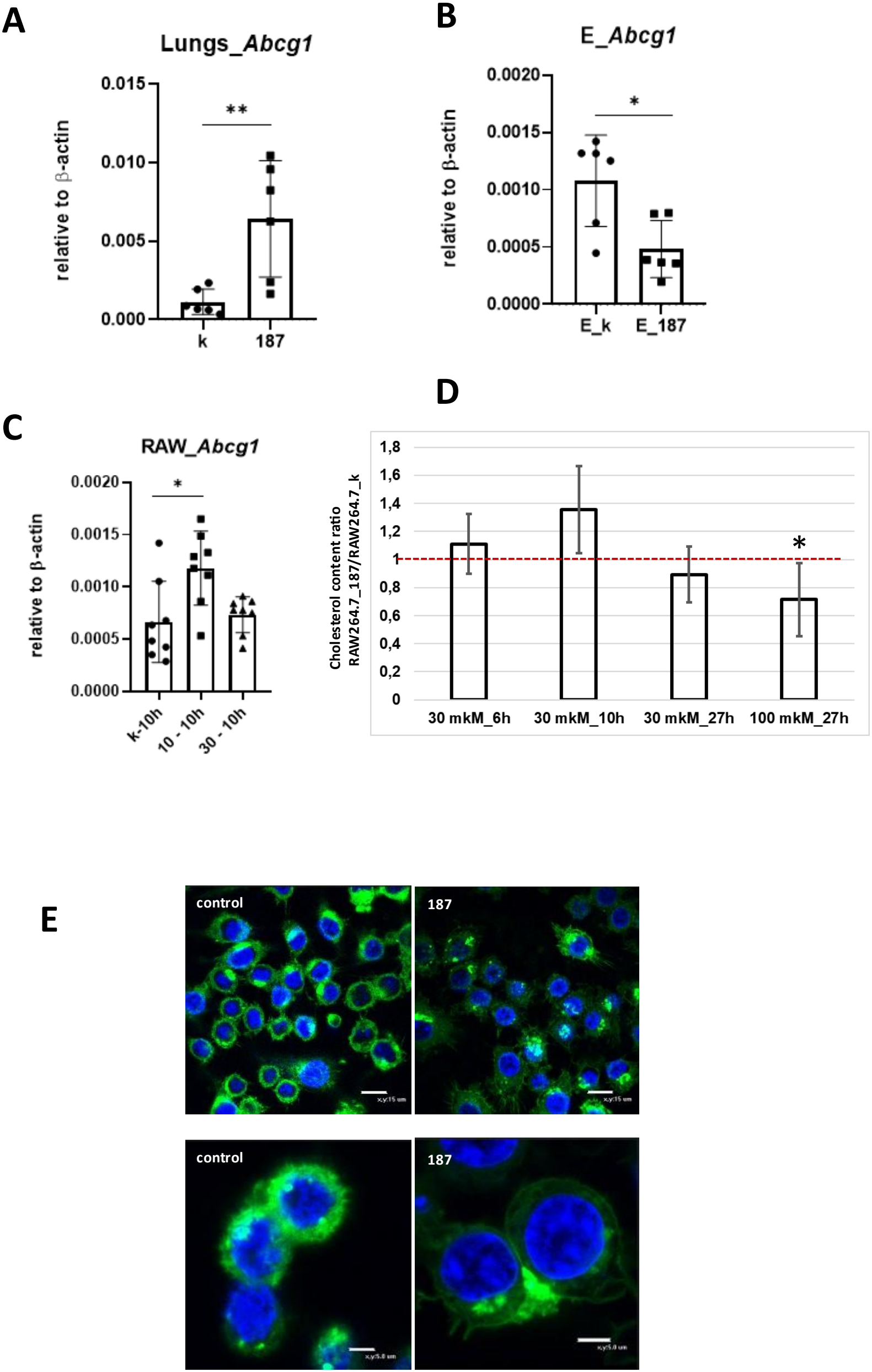
Compound 187 modulates *Abcg1* expression and cellular cholesterol content. (A, B) RT-qPCR analysis of *Abcg1* mRNA in whole lung tissue (A) and lavaged lung tissue (B) of control (k) and compound 187-treated mice, normalized to β-actin (mean ± SD; n = 6 per group; *P < 0.05, **P < 0.01). (C) *Abcg1* mRNA in RAW264.7 cells treated with 30 or 100 μM compound 187 for 10 h, normalized to β-actin. (D) Cholesterol content in RAW264.7 cells measured by HPLC, shown as the ratio of treated to untreated cells (red line = 1) after 6, 10 and 27 h at 30 μM and after 27 h at 100 μM; *P < 0.05. (E) Confocal images of control and compound 187-treated RAW264.7 cells stained with BODIPY 493/503 (green, neutral lipids/lipid droplets) and nuclei (blue). Upper row: scale bar 15 μm; lower row: higher-magnification insets, scale bar 5 μm.

Given this divergence, we hypothesized that the increase in *Abcg1* was driven by cells removed during lavage, particularly alveolar macrophages. To test this, murine RAW264.7 macrophage-like cells were treated with compound 187 at 30 μM or 100 μM for 10 h. RT-qPCR showed a significant increase in *Abcg1* mRNA at 30 μM, whereas no significant change was observed at 100 μM (Figure 6C).

To assess whether compound 187 affects cellular cholesterol content, intracellular cholesterol was extracted from RAW264.7 cells treated with 30 μM or 100 μM compound 187 and quantified by HPLC (Figure 6D). Cholesterol content did not differ significantly from that in untreated controls at 6 h and 10 h. By 27 h, cellular cholesterol tended to decrease at 30 μM and was significantly reduced at 100 μM. These data indicate a time- and concentration-dependent decrease in cellular cholesterol content, consistent with enhanced cholesterol efflux.

To assess neutral lipid and lipid-droplet content in treated and untreated RAW264.7 cells, we stained the cells with BODIPY 493/503 (Figure 6E). The fluorescence intensity was lower in cells treated with compound 187 than in control cells. In some cells (bottom inset), the reduced lipid-droplet signal was accompanied by a trend toward cholesterol efflux from the cell.

### 7. RT-qPCR assessment of RNA-seq expression changes in selected genes

Gene set enrichment analysis (GSEA) of DEGs in lung tissue (Supplementary Table 3, “GSEA L”) revealed enrichment of pathways associated with inflammatory cytokine production, specifically positive regulation of interleukin-6, interleukin-8, and interleukin-1 beta production. These gene sets primarily comprised genes encoding pattern-recognition receptors (PRRs), their adaptors, and downstream signaling components (*Tlr2*, *Tlr4*, *Tlr6*, *Tlr7*, *Tlr8*, *Nod1*, *Ifih1*, *Myd88*, *Rela*, *Syk*, *Clec7a*, *Tyrobp*, and *Trem2*). The interleukin-1 beta production gene set also included inflammasome-related genes (*Nlrp3*, *Nlrp1b*, *Nlrc4*, *Naip5*, *Pml*, *Malt1*, and *Gbp5*), as well as *Ifnar1* and *Zc3h12a*. Additionally, the IL-6 and IL-8 gene sets contained genes encoding cytokines and cytokine receptors (*Il1a*, *Il1b*, *Il1rap*, *Il33*, *Il36g*, *Il17ra*, and *Tgfb1*). Collectively, these findings suggest activation of innate immune signaling.

To validate these observations, we examined by RT-qPCR the expression of key components of the RIG-I/MDA5–MAVS pathway and related interferon signaling genes (Figure 7). In whole-lung tissue, transcript levels of *Rigi* (encoding RIG-I) and *Ifih1* (encoding MDA5) were near the limit of detection, precluding reliable quantification. In contrast, *Mavs* expression was significantly upregulated in the lungs of mice treated with compound 187 (Figure 7A).

**Figure 7.**
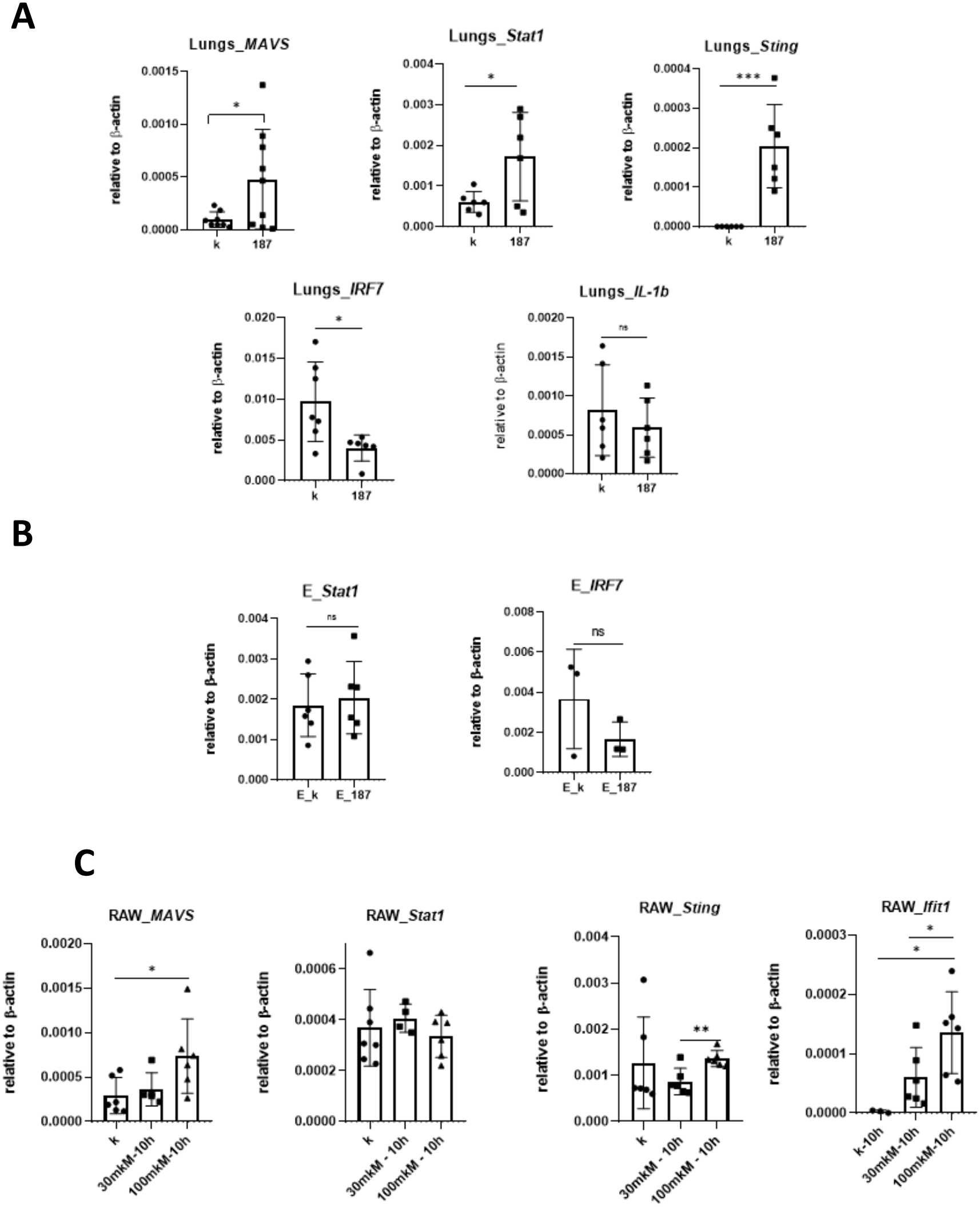
Transcription of selected RIG-I/MDA5 pathway genes in lungs (A), lavaged lungs (B), and RAW264.7 macrophage-like cells (C) after treatment with compound 187. Transcript levels were determined by RT-qPCR and normalized to β-actin mRNA. Data are presented as mean ± SD; *p < 0.05, **p < 0.01, ***p < 0.001; ns, not significant. k, control; 187, compound 187-treated; E, lavaged lungs.

Expression of *Stat1* and *Sting1* (formerly *Tmem173*, encoding STING) was also increased, whereas *Irf7* expression was downregulated. *Il1b* expression remained low and did not change significantly. In lavaged lung tissue, none of these genes showed significant changes (Figure 7B). *Mavs Sting1*, and *Il1b* transcription was very low to evaluate. *Stat1* and *Irf7* were unchanged. Because bronchoalveolar lavage depletes alveolar macrophages from the lungs, we next assessed the transcriptional response in the murine macrophage cell line RAW264.7 treated with compound 187 for 10 h (Figure 7C). Compound 187 induced a dose-dependent increase in *Mavs* and *Ifit1* mRNA, significant at 100 μM, whereas *Stat1* expression did not change. *Sting1* expression was higher at 100 μM than at 30 μM but did not differ significantly from the control. *Irf7* transcripts remained undetectable (data not shown).

## Discussion

In the present study, we characterized the *in vivo* antiviral efficacy and host-directed mechanisms of compound 187, a novel triazolo[1,5-*a*]pyrimidine derivative. While triazolo[1,5-*a*]pyrimidine scaffolds have been explored as direct-acting inhibitors of the influenza A virus (IAV) polymerase PA-PB1 interface (Massari et al., 2020; Pismataro et al., 2021), our findings demonstrate that compound 187 also exerts potent host-directed immunomodulatory and metabolic effects *in vivo*. Oral administration at 100 mg/kg/day initiated 4 h prior to viral challenge significantly improved survival, attenuated weight loss, and reduced pulmonary viral titers to levels comparable to oseltamivir. Notably, while the 200 mg/kg/day dose retained virological suppression in the lungs, it failed to confer clinical protection, indicating a narrow therapeutic window likely driven by dose-limiting toxicity during acute viral pneumonia. Because compound 187 demonstrated its optimal efficacy under a prophylactic regimen initiated prior to infection, we investigated its mechanism of action in uninfected animals and cells to capture the drug-induced "primed" host state directly, without confounding transcriptional influence from active viral replication.

A central finding of our study is the divergence in innate immune responses between whole lungs and the lung parenchyma. Whole-lung RNA-seq and RT-qPCR revealed that compound 187 selectively primes cytosolic nucleic acid-sensing and interferon-signaling pathways, upregulating *Mavs*, *Sting1*, and *Stat1* alongside broad enrichment of pattern-recognition receptor (PRR) gene sets (*Tlr2/4/6/7/8*, *Nod1*, *Ifih1*, *Nlrp3*). However, this activation was absent, and even trended downward, in macrophage-depleted lavaged lung tissue, whereas direct treatment of RAW264.7 macrophages recapitulated the whole-lung upregulation of *Mavs*, *Sting1*, *Stat1*, and *Ifih1*.

Crucially, this pre-infection priming establishes a controlled "alert" state rather than a pathological cytokine storm: *Il1b* mRNA remained at baseline, and *Irf7* was consistently downregulated in both whole- and lavaged lungs. During lethal IAV infection, excessive neutrophil infiltration is a major driver of acute lung injury (Metzemaekers et al., 2023). Consistent with a tissue-protective profile, lavaged parenchymal tissue exhibited downregulation of *Cxcl2*, its transcriptional activator *Cebpd*, and the cholinergic receptor *Chrm3*, alongside stress- and cell-cycle-arrest mediators (*Ddit4*, *Cdkn1a*). Because epithelial CXCL2 drives CXCR2-dependent neutrophil recruitment during influenza pneumonia (Konrad and Reutershan, 2012; Metzemaekers et al., 2023), compound 187 appears to simultaneously prime macrophage antiviral readiness (*via* MAVS/STING/STAT1) while dampening epithelial pro-inflammatory chemokine signaling and cellular stress prior to viral encounter.

In parallel, our findings link compound 187 to host lipid homeostasis and antiviral restriction. Whole-lung transcriptomics showed robust enrichment of cholesterol efflux and lipid mobilization pathways (*Abcg1*, *Apoa1*, *Apob*, *Ces1c*). RT-qPCR validation demonstrated that *Abcg1* was upregulated in whole lungs and RAW264.7 macrophages, but markedly downregulated in lavaged lungs. HPLC analysis confirmed that *Abcg1* induction in macrophages coincides with a time- and dose-dependent reduction in intracellular cholesterol. Because IAV relies on cholesterol-rich lipid rafts for viral entry, assembly, and budding (Barman and Nayak, 2007; Li et al., 2022), and cellular cholesterol depletion directly promotes STING trafficking and type I interferon signaling (Zhang et al., 2024), ABCG1-mediated cholesterol efflux in alveolar macrophages likely disrupts viral membrane microdomains while biochemically reinforcing the STING/STAT1 axis.

This lipid remodeling also provides a mechanistic explanation for the post-transcriptional modulation of the antiviral effector viperin (*Rsad2*). Cholesterol-rich lipid rafts serve as sites of influenza virus budding, and the interferon-inducible protein viperin interferes with this process by perturbing raft formation through inhibition of cholesterol and isoprenoid biosynthesis. Viperin also localizes to lipid droplets, and lipophagy has been implicated in its degradation. In our study, compound 187 was associated with increased *Abcg1* expression, reduced cellular cholesterol, and decreased neutral lipid staining in RAW264.7 cells, and with reduced viperin protein without changes in *Rsad2* mRNA in whole lungs. These observations raise the possibility that altered cholesterol and lipid-droplet homeostasis influences viperin protein stability, but this hypothesis was not tested directly.

Concurrently, compound 187 induced epigenetic remodeling in the lungs, marked by downregulation of *Hdac2* at both mRNA and protein levels, strong upregulation of histone genes (*H2ac20*, *H2bc18*, *H1f3*, *H1f4*, *H4c14*), and altered expression of immune-related lncRNAs (*Lncpint*, *H19*, *Carmn*). Given that HDAC2 regulates chromatin accessibility, its downregulation could reflect broad transcriptional reprogramming.

Taken together, our results propose a dual host-directed mechanism for compound 187 against IAV: (1) it promotes ABCG1-dependent cholesterol efflux and primes the MAVS/STING/STAT1 axis without inducing IL-1β or IRF7-driven hyperinflammation; and (2) it attenuates epithelial stress (*Ddit4*, *Cdkn1a*) and suppresses *Cebpd*/*Chrm3*-driven *Cxcl2* expression to limit neutrophil-mediated immunopathology. Although future studies utilizing infected cohorts and sorted primary alveolar macrophages will be needed to track these pathways during active viral replication, our findings establish compound 187 as a promising prophylactic host-directed candidate against severe influenza infection.

## Acknowledgements

This work was financially supported by the Russian Science Foundation grant № 25-25-01161 (AG).

## Authors contribution

AG and TA conceived and designed the study. YS, OB, IK, LB, MS, and DK performed the experiments. AG, EV, VM, and TA analyzed the data. AG, IK and TA prepared figures and graphs. AG, EV, and TA wrote the manuscript. All the authors read and approved the final manuscript.

## Conflict of Interest

The authors declare that the research was conducted in the absence of any commercial or financial relationships that could be construed as a potential conflict of interest.

## Data availability statement

The datasets generated in this study are publicly available in the Gene Expression Omnibus (GEO) under accession numbers GSE335030, GSE356106.

## Notes

### Competing Interest Statement

The authors have declared no competing interest.

