## Supplementary Table 1 for "Host-Directed Antiviral and Immunomodulatory Mechanisms of a Novel Triazolo[1,5-*a*]pyrimidine Derivative Against Influenza A Virus"

**Oligonucleotides used for quantitative RT-PCR**

| Name | Sequence, 5’-3’ |
| --- | --- |
| mRSAD2_for | TCTGTCATTAATCGCTTCAACGTGGACG |
| mRSAD2_rev | TTAGATTCAGGCACCAAACAGGACACCTC |
| mRIGI_for | TGGTCAGGAGGAAGCACTTGCT |
| mRIGI_rev | GCATTCAGAGCCAGCGGAGATAACAAT |
| mIfit1_for | GGCAGAAGGAAGTGTCAGCT |
| mIfit1_rev | AGAACGATAACCTTCCCGGA |
| mSTAT_for | TCACAGTGGTTCGAGCTTCAGCAGC |
| mSTAT_rev | CGAGACATCATAGGCAGCGTGCTC |
| mSTING1_for | TGTGACATGGCAAACAGGGTCTGC |
| mSTING1_rev | GCAAAACATCGACCGTGCTGGC |
| mMAVS_for | GGCTGGCTGATCAAGTGACTCG |
| mMAVS_rev | CGTAAGCCATGGTCAGGGATGTTG |
| mHDAC2_for | GGTCATCCCATGAAGCCTCA |
| mHDAC2_rev | CCCGTGGAGAGCTGACAAAA |
| mIrf7_for | GGGAGGTAGGCAGCCCTAT |
| mIrf7_rev | TAGTGTGGTGACCCTTGCCG |
| mIL-1β_for | CAACCAACAAGTGATATTCTCCATG |
| mIL-1β_rev | ATCCACACTCTCCAGCTGCA |
| mCXCL2_for | GCCCAGACAGAAGTCATAGCC |
| mCXCL2_rev | GCTCCTCCTTTCCAGGTCAG |
| mAbcg1_for | TTTTGTGCTGTTCGCTGCTC |
| mAbcg1_rev | CACAAATGTCGCAACCTGCA |
| mApoa1_for | CGGTCAAAGACAGCGGCAG |
| mApoa1_rev | GTCCCGAGTCAATGGGCC |
| mApob _for | ACGCCGTTACTGCTGCTGT |
| mApob _rev | TTCTGGAGTCAGCTGTGCCC |
| m_actin-for | GATCAAGATCATTGCTCCTCCTG |
| m_actin-rev | ACGCAGCTCAGTAACAGTCC |
